# Topological Inference of Gamma Oscillation Mechanisms

**DOI:** 10.64898/2026.12.30.777524

**Authors:** Samuel W. Akingbade, Lezio S. Bueno-Junior, Jeremiah Hartner, Brendon O. Watson, Daniel B. Forger

**Author notes:** Email address*, *Email address* (permanent email).

## Abstract

Distinct physiological mechanisms can give rise to qualitatively similar neural dynamics, making their origin difficult to infer. This raises the question of whether the geometric organization of neural dynamics can provide information about their underlying mechanisms. We investigate this question using persistent homology rank functions and supervised machine learning, with pyramidal interneuron network gamma (PING) and interneuron network gamma (ING) as mechanistically distinct test cases. Simulated local field potentials are paired to closely match overall amplitude and dominant gamma frequency, then represented through delay coordinate reconstruction, one-dimensional persistent homology, and rank functions. Classification using support vector machines demonstrates that rank functions outperform the evaluated waveform, spectral, and persistence image comparators. Direct analysis of the rank functions identifies reproducible differences in the organization of persistent loops across filtration scales. The distinction remains informative under measurement and simulation perturbations. Application to sustained hippocampal gamma bursts in rats and mice reveals both PING-like and ING-like topological signatures, with the former predominating across animals and sleep-wake states. These findings establish rank functions as an interpretable representation of mechanistically distinct simulated gamma dynamics and illustrate their potential for relating experimental neural activity to mechanistically defined reference systems.

## 1. Introduction

A fundamental question in neuroscience is whether observed neural dynamics can reveal information about the physiological mechanisms responsible for their generation. This is particularly challenging when distinct cellular and network mechanisms produce qualitatively similar patterns of neural activity. Neural oscillations provide a concrete setting in which to investigate this problem.

Gamma oscillations are rhythmic population activities that occur broadly across cortical and hippocampal circuits and are commonly associated with sensory processing, attention, memory, and interareal coordination. Although gamma is often identified by spectral power within an approximately 40 Hz to 120 Hz range, recent work has emphasized that frequency alone provides an incomplete description of a gamma rhythm. Interestingly, brain rhythms with similar spectral frequencies including gamma can arise from different cell types, synaptic interactions, and operating regimes, motivating a shift from a purely frequency-based view toward a circuit-level characterization of gamma activity [1, 2]. This means that an observed gamma-band signal may reflect different underlying generative mechanisms even when its dominant frequency appears similar.

Directly relatedly, two circuit mechanisms are frequently theorized to generate gamma oscillations in the mammalian brain: pyramidal interneuron network gamma (PING) and interneuron network gamma (ING). These mechanisms are conceptually distinct, but they can generate signals with similar amplitudes and peak frequencies. PING depends on recurrent interactions between excitatory pyramidal neurons and inhibitory interneurons, whereas ING can emerge primarily from synchronized inhibitory networks [3]. More generally, local field potentials (LFPs) are population-level measurements shaped by synaptic currents, network geometry, filtering, and the collective activity of many neurons. A central problem is therefore not simply to detect gamma, but to determine whether the temporal organization of an LFP contains information about the mechanism that generated it.

Topological data analysis (TDA) provides a powerful means of characterizing such temporal organization. Rather than describing a signal only through pointwise amplitude or frequency-domain power, TDA characterizes geometric structure across scales. Persistent homology is one of its principal tools. When a time series is transformed by delay coordinate reconstruction, temporal recurrence becomes geometric structure in a reconstructed state space, allowing persistent homology to quantify multiscale features of the resulting trajectory. Persistent homology records the appearance and disappearance of connected components, loops, and higher-dimensional features along a filtration [4, 5]. The theoretical connection between sliding-window embeddings, persistent homology, and periodicity was developed by Perea and Harer [6]. This combination is particularly natural for oscillatory signals, because recurrent dynamics can generate loop-like geometry whose organization changes as the waveform departs from simple periodicity. From a dynamical systems perspective, the geometry of reconstructed trajectories can reflect properties of the underlying dynamics, motivating the use of persistent homology to investigate whether distinct generating mechanisms give rise to distinguishable topological signatures.

In neuroscience, topological methods have been used to study the geometric organization of neural activity. For example, clique topology has revealed intrinsic geometric structure in hippocampal neural correlations [7], while persistent homology has been used to identify circular structure associated with stimulus rotation in mouse visual cortex [8]. At the waveform level, topological analysis of hippocampal sharp-wave ripples has revealed structured variation related to physiologically distinct inputs, demonstrating that topology can organize transient neural events beyond a few conventional waveform features [9]. Related applications include the analysis of whole-brain fMRI dynamics, electroencephalographic signals, and the spatial organization of neural cells [10, 11, 12]. The application of persistent homology to biological time series extends beyond brain activity. Sliding window embeddings and persistence have been used to quantify periodicity in gene-expression data [13], while related approaches have been applied to heart rate variability and physiological time series classification [14, 15]. Other biomedical applications include the topological classification of multicellular spatial patterns and tumour-immune interactions, as well as the analysis of chromatin organization [16, 17, 18]. Together, these studies illustrate the broader usefulness of topological summaries for characterizing complex structure in time-dependent and spatial data.

A practical challenge is that persistence diagrams are unordered collections whose cardinality varies across observations. Several functional and vector-based representations have therefore been developed for statistical learning, including persistence landscapes and persistence images [19, 20]. In this work, we focus on the persistent homology rank function. For a given homological dimension, the rank function records the number of independent homology classes that persist from one filtration scale to another. Rank functions have previously been used with standard statistical techniques for spatial point patterns, sphere packings, and colloidal systems [21], and recent work has established stability results under suitable metrics and demonstrated their use in functional inference and machine learning [22]. Their functional form is particularly attractive here because it preserves the joint organization of birth and survival scales while providing a common representation across signals.

Despite these advances, an important question remains: whether persistent homology provides a representation capable of distinguishing neural oscillations generated by different circuit mechanisms when readily measured characteristics, such as overall amplitude and dominant frequency, are closely matched. Addressing this question requires a controlled setting in which the generating mechanism is known. Experimental recordings provide a complementary setting in which the applicability of the resulting topological representation can be explored, although the underlying mechanisms generating the observed activity are not known independently. The distinction is particularly relevant for transient oscillatory activity, where the available observation interval may contain only a limited number of recurrent cycles.

To investigate this problem, we consider conductance-based PING and ING network models as mechanistic reference systems and combine persistent homology rank functions with supervised classification. The analysis is performed on pairs of simulated signals closely matched in amplitude and dominant gamma frequency. We further examine the correspondence between experimental hippocampal gamma activity and the topological signatures identified in the simulations.

The main contributions of this work are fourfold. First, we formulate a rank function representation of gamma signals reconstructed in state space and demonstrate its discriminatory ability using support vector machines in a mechanistically controlled PING and ING setting. Second, we identify regions of the canonical rank function that differ systematically between the two mechanisms across filtration scales, providing an interpretable description of their topological distinction. Third, we test the stability of this distinction under measurement perturbations and its generalization to newly generated simulations outside the original training ensemble. Finally, we illustrate the applicability of the framework to experimental neural activity by examining hippocampal gamma bursts, identifying both PING-like and ING-like topological signatures and a predominance of the former across animals, species, and sleep-wake states.

The remainder of the paper is organized as follows. Section 2 describes the PING and ING reference simulations, LFP construction, and matched-cohort design. Section 3 provides an intuitive description of the persistent homology rank function framework, with its detailed mathematical formulation provided in the supplementary material. Section 4 presents the classification and validation analysis, the primary discrimination results, and examines the population-level topological signatures, robustness to measurement conditions, and generalization to unseen simulation settings. Section 5 extends the analysis to experimental hippocampal gamma oscillations. Section 6 summarizes the findings and discusses their implications for the characterization of neural dynamics.

## 2. Mechanistic simulations and matched cohort

This section describes the mechanistic reference systems used throughout the study. The PING and ING networks provide controlled simulations in which the generating mechanism is specified by the network construction. We summarize the model components required to interpret the simulated LFPs and then describe the matched signal cohort used for the topological data analysis.

### 2.1. Mechanistic PING and ING simulations

The neuronal dynamics and network architecture follow the conductance-based gamma models of Susin and Destexhe [23], implemented in Brian 2 [24]. Both networks contain regular-spiking excitatory (RS) neurons and fast-spiking inhibitory (FS) neurons. The PING regime is generated through reciprocal excitation and inhibition between these populations. The ING model retains the RS and FS populations and includes an additional recurrent fast-spiking oscillator population, denoted FS2, whose inhibitory coupling supports the ING rhythm. Neurons are described by the adaptive exponential integrate-and-fire model

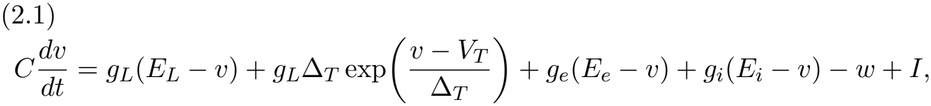

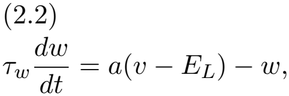

with exponentially decaying excitatory and inhibitory synaptic conductances,

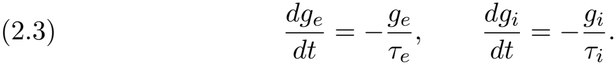

Here *C* is the membrane capacitance, *g*_*L*_ and *E*_*L*_ are the leak conductance and reversal potential, *g*_*e*_ and *g*_*i*_ are excitatory and inhibitory synaptic conductances with reversal potentials *E*_*e*_ and *E*_*i*_, respectively, and *w* is the adaptation current. The parameter *a* controls the continuous subthreshold adaptation term in Eq. (2.2). The parameter *b* enters the spike-reset rule rather than the differential equations: after a spike, the membrane potential is reset and the adaptation variable is updated as *w ← w* + *b*. In the implementation used here, RS neurons have *a* = 4 nS, *b* = 20 pA, and Δ_*T*_ = 2 mV, whereas FS and FS2 neurons have *a* = *b* = 0 and Δ_*T*_ = 0.5 mV. The remaining membrane and synaptic parameters follow the original model.

Each network contains 25,000 neurons. The principal structural differences between the two regimes are summarized in Table S1. The PING network consists of 20,000 RS and 5,000 FS neurons. The ING network retains 20,000 RS neurons while partitioning the inhibitory population into 4,000 FS and 1,000 FS2 neurons. Connections among the RS and FS populations use a baseline probability of 0.02 in both regimes. The ING-specific FS2 population is more strongly recurrently coupled, with FS2-related connection probabilities ranging from 0.03 to 0.60 in the implementation. Synaptic transmission uses a 1.5 ms delay. Background excitation is supplied by independent Poisson sources firing at 2 Hz, together with a weak time-varying common drive.

### 2.2. Simulated local field potentials

The spiking activity is converted to an LFP simulation using the kernel-based forward model of Telenczuk et al. [25]. This approach maps spike times to extracellular field contributions through cell-type-dependent temporal kernels combined with distance-dependent attenuation, providing an efficient forward approximation of population LFP from point-neuron network activity. The LFP construction uses a sampled subnetwork of 1000 neurons uniformly distributed over a 0.2 *×* 0.2 mm planar region, with a virtual electrode positioned at its center. The sampled population preserves the composition of the corresponding network: 800 RS and 200 FS neurons for PING, and 800 RS, 160 FS, and 40 FS2 neurons for ING. Contributions from the sampled neurons are summed to obtain the simulated LFP.

Each network realization is simulated for 1.5 s with an integration step of 0.1 ms. The first 1 s is discarded as transient, leaving a 500 ms signal for analysis. The simulated LFP is represented on the same temporal grid, corresponding to a sampling rate of 10 kHz. Before feature extraction, the LFP is mean-centered and filtered in the 30 Hz to 80 Hz band using a fourth-order Butterworth band-pass filter applied in zero phase. The resulting gamma-filtered waveform is the signal used in the topological and classification analyses.

### 2.3. Construction of a matched PING and ING cohort

A central design objective is to prevent the classification problem from being solved simply by differences in overall amplitude or dominant gamma frequency. We therefore construct a one-to-one matched cohort before applying persistent homology or machine learning. Candidate PING and ING simulations are summarized by the centered root mean square amplitude of the full 500 ms gamma-filtered trace and by the dominant frequency within the gamma analysis band obtained from its Welch power spectral density (Welch PSD).

For centered RMS values *a* and *b*, amplitude mismatch is quantified by the symmetric percentage difference

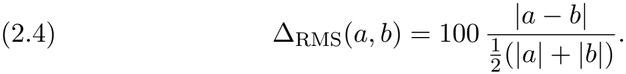

A PING and ING pair is admissible when

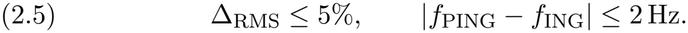

Pairing is performed globally under a one-to-one assignment so that each simulated trace can appear in at most one pair and the aggregate amplitude/frequency mismatch is minimized among admissible matches.

The resulting cohort contains 154 matched PING and ING pairs, or 308 traces. Matching is substantially tighter than the admissibility bounds: the mean centered RMS mismatch is 1.32% (median 0.70%, maximum 4.84%), and the mean absolute dominant-frequency difference is 0.88 Hz (median 0 Hz, maximum 2 Hz). Mean dominant frequency is 48.86 Hz for PING and 49.69 Hz for ING, with the matched traces spanning approximately 38 Hz to 66 Hz. Thus, the classification problem is deliberately constructed so that amplitude and dominant gamma frequency provide little direct separation. A representative matched pair and the pairwise matching diagnostics are shown in Figure S1; the resulting pairs lie close to the identity relation for both centered RMS and dominant gamma frequency.

## 3. Persistent homology rank function framework

The motivation for the topological analysis is that gamma oscillations generated by different physiological mechanisms may exhibit similar amplitudes and dominant frequencies while differing in the temporal organization of their dynamics. Rather than describing the gamma-filtered LFP signals directly through their amplitude or frequency content, we examine the geometric structure of trajectories reconstructed from these signals and characterize this structure across a range of scales using persistent homology. The resulting topological information is represented through a rank function, which allows systematic comparison across observations. Figure 1 illustrates the successive stages of this procedure.

**Figure 1.**
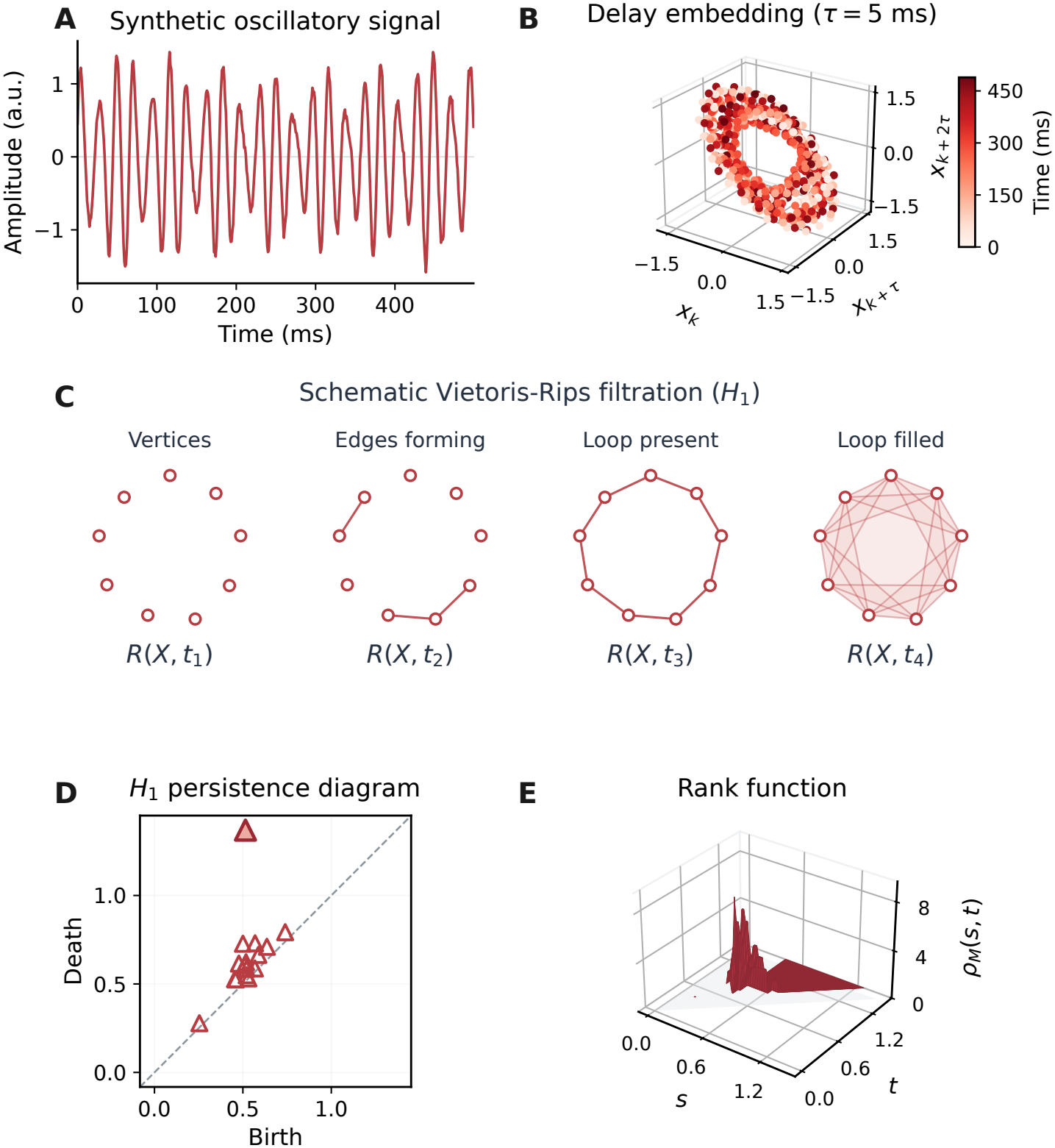
Illustration of the persistent homology rank function pipeline. (A) Synthetic oscillatory time series. (B) 3D delay coordinate reconstruction; color intensity indicates progression through the time series. (C) Schematic four-stage Rips filtration of a separate point cloud, illustrating the appearance and subsequent filling of a one-dimensional loop as the filtration scale increases. (D) *H*_1_ persistence diagram obtained by computing persistent homology of the Rips filtration of the subsampled delay-coordinate reconstruction in panel B. (E) The corresponding persistent homology rank function *ρ*_*M*_ (*s, t*).

The first step is to transform the LFP time series into a geometric trajectory through delay coordinate reconstruction. The theoretical basis for this construction is provided by Takens’ embedding theorem [26]. This procedure is illustrated using an oscillatory time series in Figure 1(A–B). At each time point, rather than considering the signal value alone, we consider it together with signal values at successive time delays. These values form the coordinates of a point in a multidimensional space. Repeating this procedure along the time series produces a trajectory whose geometry reflects the temporal relationships between signal values. For an oscillatory signal, the repeated evolution of the signal through successive cycles can give rise to loop-like structures in the reconstructed trajectory. The geometry of these structures depends on the temporal organization of the signal, providing a means of examining differences between oscillations that may not be apparent from their overall amplitudes or dominant frequencies. For further examples of the application of persistent homology to time series through delay coordinate reconstruction, see [27, 28].

To characterize this geometry, we use persistent homology, a mathematical tool that identifies topological features and examines how they persist across different scales. The underlying idea is illustrated using a separate point cloud in Figure 1C. At a sufficiently small scale, the points are treated as isolated vertices. As the scale increases, nearby points become connected, and groups of mutually connected points form higher-dimensional simplices. Loops may emerge as connections develop and subsequently disappear as their interiors become filled. Persistent homology records the scale at which each independent loop appears (its birth) and the scale at which it disappears (its death). Rather than examining the geometry at a single scale, this procedure characterizes its organization across a range of scales.

The birth and death values are summarized in a persistence diagram (Figure 1D), in which each point represents a persistent topological feature. In this work, we focus on one-dimensional persistent homology, corresponding to loops in the reconstructed trajectory. Differences in the geometry of reconstructed oscillations can therefore manifest as differences in the number of persistent loops, the scales at which they appear and disappear, and the extent to which they persist.

Although persistence diagrams provide a compact description of these features, different signals may produce diagrams containing different numbers of points, making direct comparison using standard statistical and machine learning methods less straightforward. We therefore represent the persistence information through the persistent homology rank function (Figure 1E).

For any two ordered filtration scales *s ≤ t*, the rank function *ρ*_*M*_ (*s, t*) records the number of independent loops that have appeared by scale *s* and remain present at scale *t*. Evaluating this quantity across different pairs of scales produces a surface describing the organization of persistent loops throughout the filtration. A loop that persists over a wide range of scales contributes to a larger region of this surface than a short-lived loop. Moreover, two loops with identical persistence lengths can contribute to different regions of the surface if they appear and disappear at different scales.

This distinction is important because differences between oscillatory dynamics need not be reflected simply in the number or total lifetime of persistent loops, but may instead be reflected in how these loops are organized across scales. In the one-parameter setting considered here, the complete rank function retains the same topological information as the persistence diagram [22]. Its advantage is therefore not the introduction of new topological information, but the representation of that information in a form that facilitates comparison across signals.

For the computational analysis, the rank function is represented on a common 20 *×* 20 grid of filtration scales, yielding a 400-dimensional feature representation for each signal. The use of a common grid ensures that corresponding entries describe the same pairs of filtration scales across observations within each analysis. This representation serves two purposes. First, it allows us to use supervised machine learning to assess whether the topological signatures of PING and ING dynamics are distinguishable. Second, it allows us to identify the regions of the rank function domain in which the two mechanisms differ, providing an interpretable characterization of their topological distinction.

The same mathematical framework is applied to both simulated and experimental gamma LFP signals. A detailed mathematical formulation of persistent homology, the rank function, its discretization, and delay coordinate reconstruction is provided in Supplementary Section S1.

## 4. Topological discrimination of simulated ping and ing dynamics

### 4.1. Classification and validation

The rank function representation is evaluated against two classes of comparators. The first consists of conventional signal features designed to determine whether the PING and ING distinction can be explained by amplitude or spectral information. Centered RMS and dominant gamma frequency are each used as one-dimensional baselines. A higher dimensional Fourier baseline is obtained from Welch power spectral density coefficients in the 30 Hz to 80 Hz band.

The second comparator is a persistence image, which provides an alternative fixed-dimensional vectorization of the same persistence diagrams. Persistence images are computed on a 20 *×* 20 pixel grid with spread parameter 1.0, yielding 400 features per signal. This comparison is particularly informative because the persistence image and rank function have the same nominal dimension but encode the diagram differently: the persistence image forms a smoothed image of persistence diagram points, whereas the rank representation records cumulative birth and survival counts across filtration scales.

Classification uses a support vector machine with a radial basis function kernel. For every representation, feature standardization is included within the classification pipeline and is fit only to the training observations of each cross-validation fold. The rank function classifier therefore receives only the standardized rank vector; centered RMS and dominant frequency are not included among its input coordinates.

Because the simulation cohort is constructed from matched PING and ING pairs, validation is grouped by pair identifier. Five-fold grouped cross validation keeps both members of each matched pair in the same fold, preventing one member of a pair from entering the training set while its counterpart appears in the test set. The primary classification analysis uses the 154 matched pairs defined in Section 2.3, with each test fold containing 30 or 31 previously unseen pairs. The area under the receiver operating characteristic curve (AUC) is treated as the primary discrimination measure.

To assess whether the observed ordering of representations depends strongly on a particular five-fold partition, a repeated grouped analysis is also used. The 154 pair identifiers are randomly partitioned into five group-disjoint folds, and the procedure is repeated 20 times, producing 100 common evaluation splits. Exactly the same splits are applied to centered RMS, peak frequency, Welch PSD, persistence image, and rank function features. These repeated splits are used to assess the stability of the relative performance ordering across alternative partitions of the matched cohort rather than as independent experimental replicates.

A pair-preserving permutation analysis provides a separate label randomization control. Within each matched pair, the PING and ING labels are independently swapped with probability 1*/*2, preserving pair structure while breaking the association between topology and mechanism. The complete grouped classification analysis is repeated for 1000 such permutations, and an empirical *p*-value is computed using the proportion of null AUC values at least as large as the observed value, with the standard finite permutation correction.

Finally, embedding dimension and delay are varied around the selected configuration to assess the sensitivity of classification performance to these parameter choices.

### 4.2. Discrimination of PING and ING dynamics

The rank function representation provides strong discrimination between the matched PING and ING traces. In the five-fold grouped analysis, the rank classifier reaches a mean AUC of 0.942 *±* 0.012. In contrast, centered RMS remains close to chance at 0.521 *±* 0.015, and dominant frequency alone reaches 0.577 *±* 0.011. These results are consistent with the matching design: neither of the two controlled signal characteristics is sufficient to explain the classification performance of the rank representation. The Welch PSD is substantially more informative, reaching AUC 0.868 *±* 0.033, while the persistence image reaches 0.852 *±* 0.035. The rank function therefore provides the highest discrimination among the predefined representations considered here.

The same ordering is evident in the mean ROC curves and across repeated grouped cross-validation splits (Figure 2). Across the 100 common evaluation splits, mean AUC is 0.939 for the rank function, 0.871 for Welch PSD, 0.849 for the persistence image, 0.577 for peak frequency, and 0.522 for centered RMS. The preservation of this ordering across repeated partitions indicates that the relative performance of the representations is not peculiar to one particular five-fold split.

**Figure 2.**
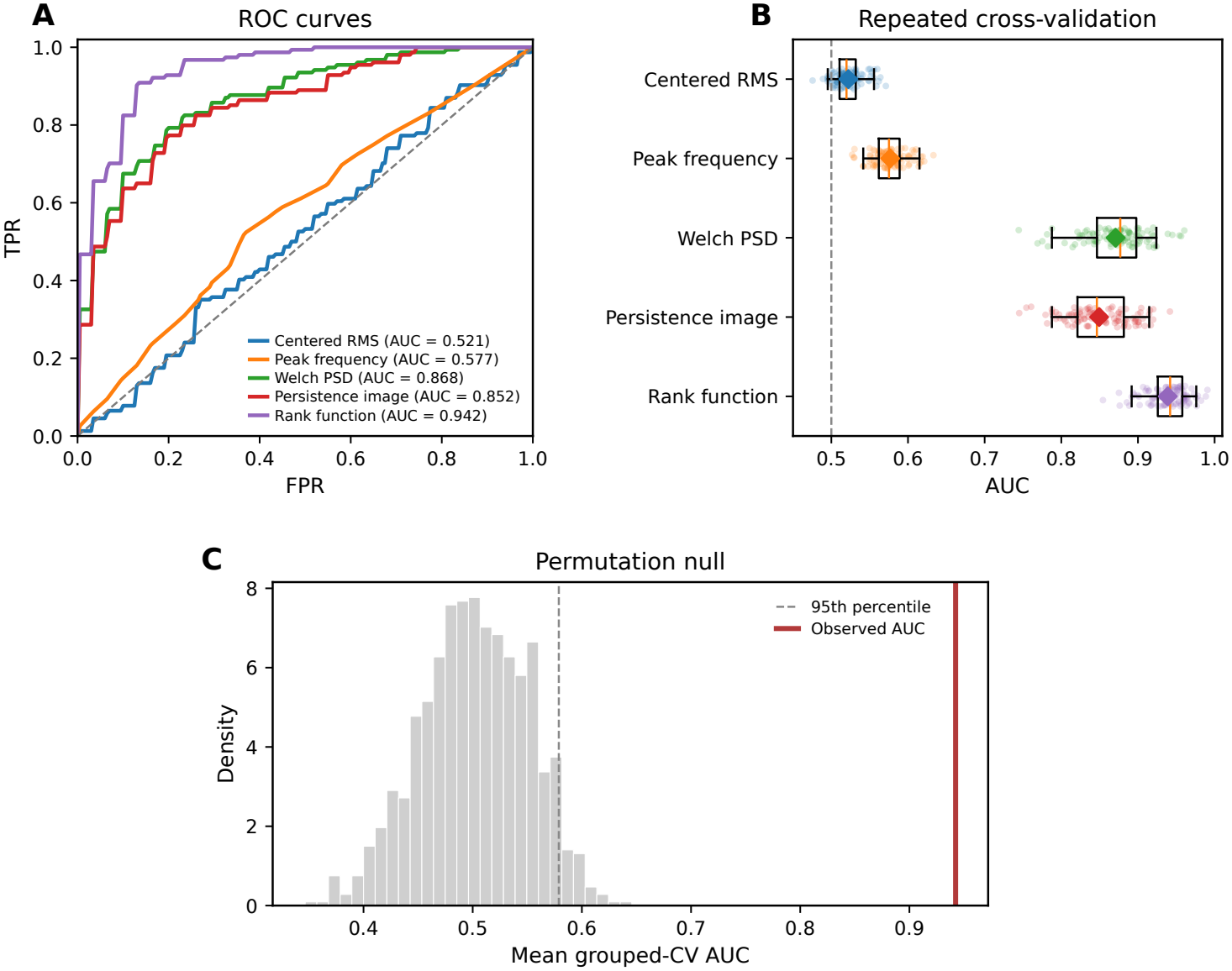
Discrimination of matched PING and ING simulations and statistical validation. (A) Mean ROC curves from five-fold grouped cross-validation for the five representations. FPR and TPR denote false positive rate and true positive rate, respectively. AUC values are averaged across folds. (B) AUC distributions across 20 repeated five-fold grouped partitions, using the same 100 evaluation splits for all representations. Boxes show the interquartile range with median lines, whiskers show the 5th and 95th percentiles, points represent individual splits, and diamonds indicate means. (C) Pair-preserving permutation null distribution for the rank function classifier from 1,000 within-pair label permutations. The vertical line marks the observed AUC, and the dashed line marks the 95th percentile of the null distribution; empirical p=0.001.

The result is also stable to nearby topological parameter choices. The selected configuration including *m* = 5, 12 ms delay, and a 20 *×* 20 rank grid, yields AUC 0.9423 in the fixed grouped evaluation and lies within a broad high performing region of the parameter sweep. Embedding dimensions approximately 5 to 7 and delays approximately 12 ms to 14 ms remain strongly discriminative, indicating that the final setting is not an isolated optimum.

The pair-preserving permutation test provides a complementary null comparison. The observed grouped AUC is 0.9423, whereas the null distribution has mean 0.5018, 95th percentile 0.5789, 99th percentile 0.6024, and maximum 0.6457 across 1000 permutations. No permuted labeling reaches the observed score, giving an empirical *p* = 0.001 under the standard finite permutation correction. The observed discrimination therefore lies well outside the pair-preserving permutation null distribution (Figure 2).

The strong PSD performance shows that the matching procedure does not remove all frequency-domain structure; only amplitude and dominant peak frequency are explicitly controlled. Accordingly, the present results do not imply that topology contains information unavailable to every possible spectral representation. Rather, they show that under the benchmark considered, the rank function provides a particularly effective organization of the delay-reconstructed *H*_1_ persistence information and yields stronger discrimination than the other evaluated representations.

### 4.3. Scale-dependent organization of PING and ING rank functions

Classification establishes that the rank representation is predictive, but it does not by itself identify which filtration scales differ between mechanisms. We therefore compare the population rank functions directly. For each of the matched pairs, raw rank counts are retained rather than standardized classifier features. Mean PING and ING rank functions are computed on the common 20 *×* 20 grid. Statistical interpretation is restricted to the canonical region *s ≤ t*.

Cellwise paired differences are assessed with matched pair sign-flip tests, and uncertainty is estimated by paired bootstrap resampling. To account for dependence among rank function values, false discovery rate is controlled across the 210 canonical grid cells using the Benjamini and Yekutieli procedure [29]. With 5000 sign-flip permutations and 5000 bootstrap resamples, 19 canonical cells remain significant at *q <* 0.05.

The direction of the PING and ING difference changes across filtration scale. The population rank functions therefore reveal localized, scale-dependent differences rather than a uniform shift in rank magnitude (Figure 3). At lower scales, selected regions show larger PING rank, whereas at intermediate scales ING exhibits larger rank. For example, near *s* = *t ≈* 3.47, mean rank is approximately 56.3 for PING and 41.0 for ING, whereas near *s* = *t ≈* 5.79 the ordering reverses, with mean rank approximately 11.6 for PING and 25.9 for ING. The latter difference has a paired standardized effect size close to *−*1. These scale-specific reversals illustrate how a single scalar summary can obscure the distinction: PING and ING differ in where persistent loops are organized across the filtration scales, not merely in their overall number or lifetime.

**Figure 3.**
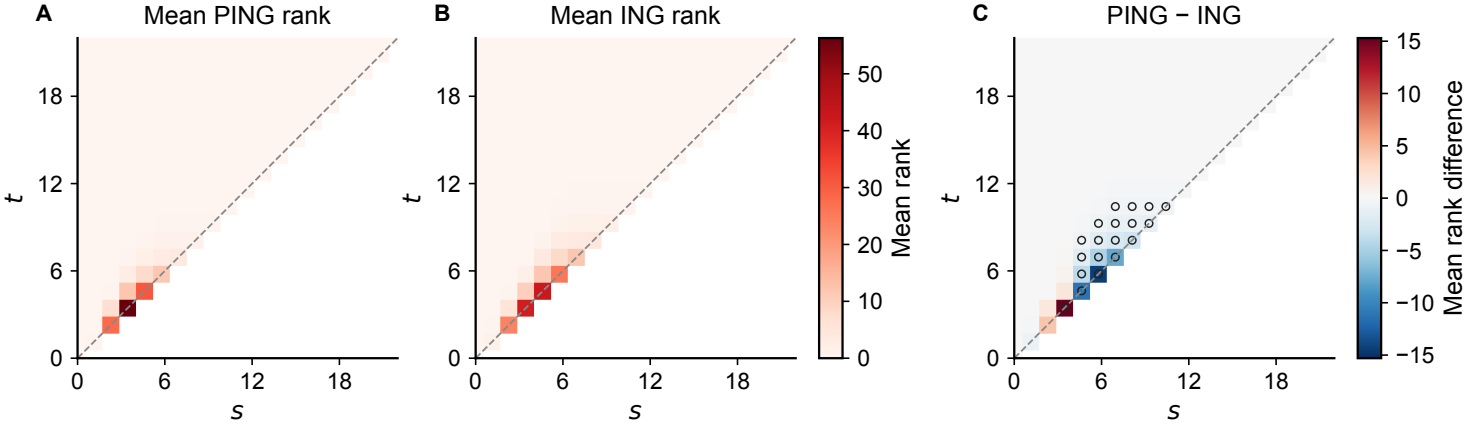
Scale-dependent organization of PING and ING persistent homology rank functions. (A,B) Mean raw rank functions for PING and ING oscillations, respectively, shown on a common scale. (C) Difference between the mean rank functions, with open circles indicating significant cellwise differences after false discovery rate correction (*q <* 0.05) over the canonical domain *s ≤ t*.

This result provides an interpretable counterpart to the classification analysis by identifying systematic differences in the birth and survival organization of persistent loops across filtration scales.

### 4.4. Robustness of rank function classification

The primary analysis uses a standardized 500 ms observation interval. To investigate how much trajectory information is required to distinguish the two mechanisms, we repeat the rank function analysis at observation durations of 150, 200, 300, and 400 ms. PING and ING signals are matched separately at each duration under the amplitude and frequency tolerances defined in Section 2.3, with interpolated spectral peak locations additionally constrained to differ by no more than 2 Hz. This yields 154 matched pairs at each duration up to 300 ms and 134 pairs at 400 ms. Classification is performed on waveforms normalized to unit RMS after mean subtraction, with embedding parameters selected through nested grouped cross-validation.

Performance increases systematically with observation duration, with mean AUCs of 0.724, 0.806, 0.899, and 0.922 at 150, 200, 300, and 400 ms, respectively. The improvement with longer observation intervals is consistent with the importance of recurrent trajectory information for characterizing persistent loop structure across filtration scales. Nevertheless, the discrimination retained at 200 ms supports the application of the framework to sustained gamma bursts in experimental recordings.

Robustness to additive noise is assessed across signal-to-noise ratios from 30 dB to *−*5 dB. The clean repeated grouped AUC is approximately 0.939. Performance remains approximately 0.93 at 30 dB and 20 dB, 0.906 at 10 dB, and 0.860 at 5 dB. Under more severe contamination, AUC decreases to 0.768 at 0 dB and 0.626 at *−*5 dB. Thus, discrimination degrades gradually rather than collapsing under modest noise, while the severe-noise regime makes clear the practical limitations of the representation. The extent of waveform distortion at different SNR levels is illustrated in Figure S3.

Sampling rate robustness is tested by anti-aliased downsampling while keeping the physical embedding delay close to 12 ms. AUC changes little across a tenfold range of sampling rates: approximately 0.939 at 10 kHz, 0.927 at 5 kHz, 0.925 at 2 kHz, and 0.930 at 1 kHz. The persistence of performance at 1 kHz indicates that the discrimination is not dependent on the unusually dense temporal sampling of the original simulations, provided the embedding delay is interpreted in physical time.

Overall, these results show that the rank function representation remains stable across substantial reductions in sampling rate and moderate measurement noise, while benefiting from longer observation windows that provide more recurrent trajectory information (Figure S2).

### 4.5. Generalization to unseen simulation conditions

Cross-validation evaluates new observations drawn from the same simulation design as the training set. We therefore perform a stronger transfer test in which the classifier is trained once on the complete original matched cohort and then applied, without retraining or recalibration, to newly generated PING and ING simulations. Thirty previously unseen stochastic seeds are generated for each of seven conditions: the nominal model, reduced and increased shared RS/FS connectivity (0.015 and 0.025 versus nominal 0.020), shorter and longer synaptic delay (1 ms and 2 ms versus nominal 1.5 ms), and lower and higher external drive modulation rates (0.5 Hz and 1.5 Hz versus nominal 1 Hz). The structural features that define the PING and ING mechanisms are left intact.

Unlike the primary matched cohort experiment, these perturbation sets are not rematched for RMS amplitude or dominant frequency. This is intentional: the question here is not whether topology distinguishes mechanisms after nuisance matching, but whether a classifier trained in the controlled reference domain retains useful mechanistic ordering when surrounding simulation conditions are allowed to change naturally.

Generalization to new nominal seeds remains strong, with AUC 0.928 (paired bootstrap 95% interval approximately 0.852 to 0.988). Changing shared connectivity produces AUC 0.989 for the lower connectivity condition and 0.980 for the higher connectivity condition. Increasing synaptic delay to 2 ms yields AUC 0.940, whereas reducing it to 1 ms yields 0.888. External drive perturbations are more challenging: AUC is 0.891 for the lower drive condition and 0.823 for the higher drive condition. Across all seven unseen conditions, AUC ranges from 0.823 to 0.989. The classifier therefore retains substantial discrimination across newly generated simulations and each of the tested parameter perturbations (Figure S4).

The difference between AUC and fixed-threshold accuracy under some perturbations is informative. In several conditions, relative PING and ING ordering remains strong even when classifier scores shift with respect to the decision threshold learned from the nominal training domain. We therefore retain AUC as the primary transfer measure and do not recalibrate the classifier on the perturbed sets. The pattern indicates that shared connectivity and moderate changes in synaptic delay preserve the learned rank function distinction particularly well, whereas perturbations of external drive modulation produce the largest reductions in discrimination performance. The persistence of above-chance separation under all tested perturbations supports the view that the classifier is not merely memorizing individual stochastic realizations.

## 5. Topological characterization of experimental hippocampal gamma oscillations

The discrimination retained at shorter observation durations motivates the extension of the rank function framework to experimental gamma oscillations. In this section, we investigate the extent to which hippocampal gamma activity in rats and mice exhibits topological signatures associated with the mechanistically defined PING and ING reference systems.

### 5.1. Experimental recordings and gamma burst detection

We analyze hippocampal local field potential (LFP) recordings from five Nile grass rats and five mice, comprising approximately 214 hours of scored wakefulness and sleep. The rat dataset consists of five recordings, with hippocampal electrodes targeting CA1. Recording sites corresponding to the putative CA1 pyramidal cell layer are selected on the basis of sharp wave ripples and polarity reversals across recording depths. The mouse dataset comprises 14 home cage recording sessions from the recording series described in [30, 31], which also provide details on animal sex, age, and strain. Linear silicon probes with 64 recording sites extend through the somatosensory cortex toward the hippocampus. We use a distal recording site corresponding to the hippocampal region. Further details of the surgical and recording procedures are provided in the Animal methods and ethics section.

The signals are acquired at 20 kHz and downsampled to 10 kHz for analysis. We consider three sleep-wake states: wakefulness (WAKE), non-rapid eye movement sleep (NREM), and rapid eye movement sleep (REM), using the available sleep state annotations. The sleep state annotation procedures for the mouse recordings are described in [30, 31]. Gamma activity is isolated by band-pass filtering between 30 and 80 Hz, with 60 Hz line interference assessed in both datasets and removed where necessary.

Gamma bursts are identified using a dual-threshold approach [32, 33].

Let *x*_*γ*_(*t*) denote the LFP filtered in the gamma band. Its instantaneous amplitude is given by

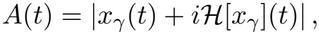

where ℋ denotes the Hilbert transform. Let Ã(*t*) denote its Hilbert amplitude envelope smoothed over a 25 ms window. To reduce the influence of extreme amplitudes on threshold estimation, we define the robust standardized envelope

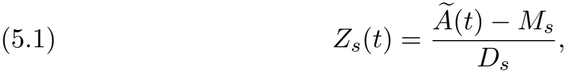

where *M*_*s*_ is the median of the smoothed amplitude envelope within sleep-wake state *s*, and *D*_*s*_ is the corresponding median absolute deviation scaled by 1.4826 for consistency with the standard deviation under a Gaussian reference distribution. These quantities are estimated separately for each recording and sleep-wake state.

The upper threshold *Z*_*s*_ = 2 identifies elevated gamma activity, while the lower threshold *Z*_*s*_ = 1 determines its temporal extent. To accommodate brief amplitude fluctuations within an episode, we permit interruptions of up to 20 ms below the lower threshold, following the principle of merging closely spaced gamma events [34]. We additionally impose a continuity requirement on each candidate interval *I*:

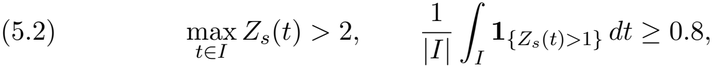

where |*I*| denotes the interval duration and **1** is the indicator function. In the sampled envelope, the second condition corresponds to the fraction of samples above the lower threshold. This continuity requirement limits the merging of temporally separated events. Episodes are restricted to contiguous intervals of a single sleep-wake state.

Consistent with the duration analysis in Section 4.4, we retain gamma episodes lasting at least 200 ms. Segments containing recording artifacts and episodes with ambiguous spectral peaks near 60 Hz are excluded. To distinguish oscillatory activity from fluctuations in the spectral background [35, 36, 37], we require spectral power within *±*5 Hz of the dominant gamma peak in the broadband signal to be at least three times the corresponding estimated background power. The background is estimated by interpolation in log-log coordinates between the 15–25 and 85–150 Hz frequency bands.

Figure 4 illustrates detected gamma episodes across species and sleep-wake states. The resulting dataset comprises 8,970 sustained gamma bursts, including 4,615 rat bursts and 4,355 mouse bursts.

**Figure 4.**
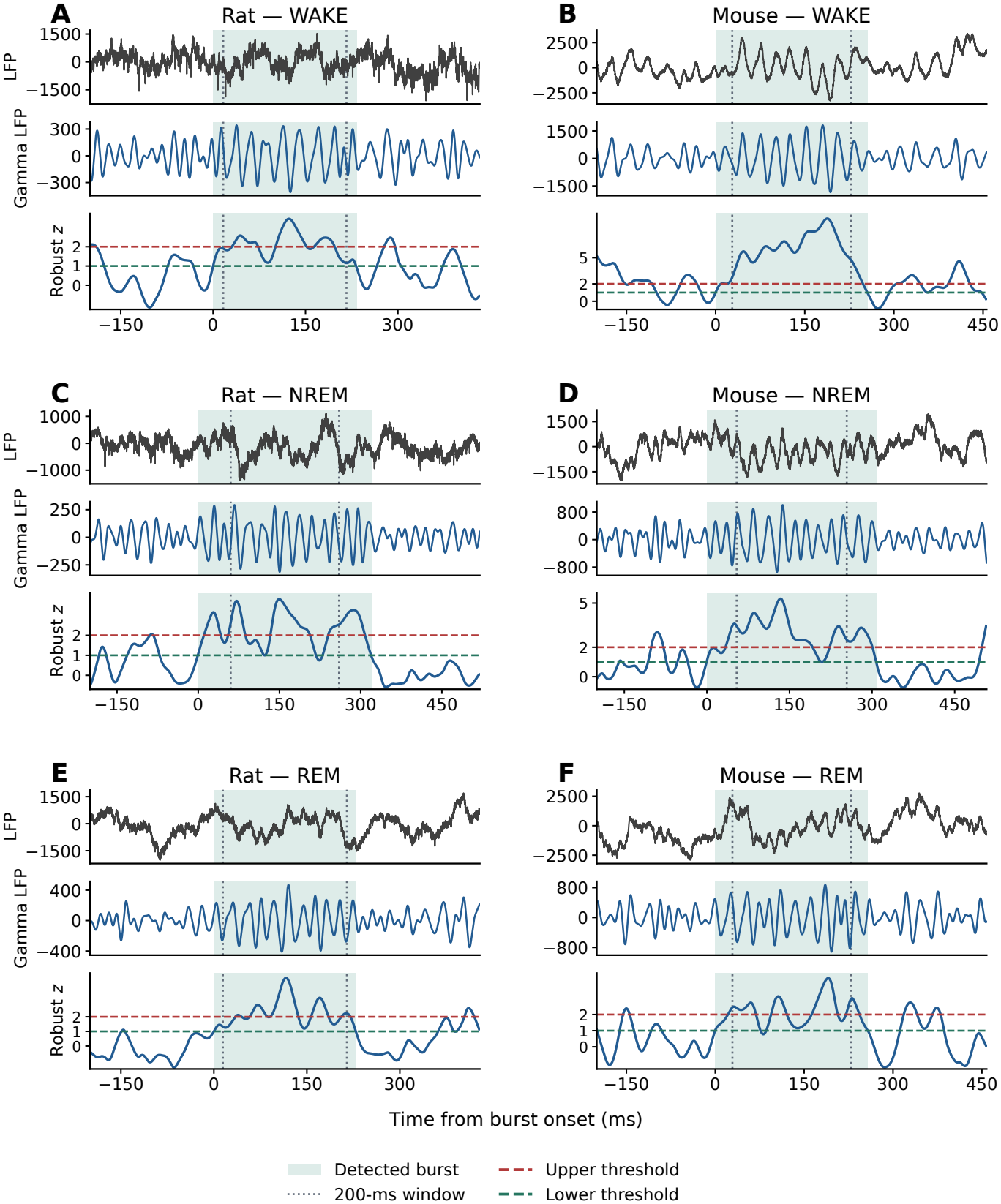
Detection of sustained gamma bursts in experimental hippocampal recordings. Examples of gamma bursts during wakefulness, NREM sleep, and REM sleep in rats and mice. Each example shows the broadband LFP, the gamma filtered signal, and the robust standardized amplitude envelope. LFP amplitudes are expressed in counts. Horizontal dashed lines indicate the detection thresholds, green shaded regions denote the detected gamma episodes, and vertical dotted lines delimit the central 200 ms intervals used for topological analysis.

### 5.2. Topological classification of experimental gamma bursts

For each gamma burst, we extract the central 200 ms waveform and apply the topological representation introduced in Section 3. To account for differences in the amplitude scales of simulated and experimental signals, each waveform is expressed relative to its mean and normalized to unit root mean square amplitude.

The normalized waveforms are reconstructed using embedding dimension *m* = 3 and a temporal delay of 14 ms. The corresponding *H*_1_ persistence diagrams are represented by rank functions on a common 20 *×* 20 grid over the filtration interval [0, 6].

The support vector machine is trained on the rank functions of the complete 200 ms simulation reference cohort and applied directly to the experimental rank functions. We refer to experimental gamma bursts assigned to the PING and ING reference classes as PING-like and ING-like, respectively. These designations characterize the correspondence between experimental topological representations and the simulation reference mechanisms, rather than directly identifying the cellular processes responsible for individual oscillations. The continuous classifier decision scores provide a complementary description of this correspondence beyond the binary assignments.

### 5.3. PING-like and ING-like signatures across animals and sleep-wake states

Experimental hippocampal gamma bursts exhibit topological signatures associated with both simulation reference mechanisms. The distribution of classifier outputs nevertheless shows a consistent predominance of PING-like signatures. Among the 4,615 rat gamma bursts, 3,952 (85.6%) are classified as PING-like and 663 (14.4%) as ING-like. The corresponding proportions in mice are 82.3% and 17.7%, respectively (Table 1).

**Table 1.** Experimental recording cohorts and classification of sustained hippocampal gamma bursts. Recording duration corresponds to the total time assigned to wakefulness, NREM sleep, and REM sleep. Percentages are calculated relative to the total number of bursts within each species.

| Dataset | Animals | Sessions | Hours | Bursts | PING-like | ING-like |
|---|---|---|---|---|---|---|
| Rats | 5 | 5 | 123.24 | 4,615 | 3,952 (85.6%) | 663 (14.4%) |
| Mice | 5 | 14 | 90.80 | 4,355 | 3,582 (82.3%) | 773 (17.7%) |
| Total | 10 | 19 | 214.04 | 8,970 | 7,534 (84.0%) | 1,436 (16.0%) |

The predominance of PING-like classifications is also apparent in the continuous distributions of classifier decision scores (Figure 5A). Both distributions are concentrated primarily within the PING-like region of the decision function, but extend into the ING-like region, reflecting heterogeneity in the topological organization of experimental gamma dynamics. Across all individual animals, the classifier score distributions exhibit a single dominant mode on the positive side of the decision boundary (Figure S5), consistent with the species-level distributions. Thus, the absence of clear bimodality in the pooled distributions is also observed at the individual animal level.

**Figure 5.**
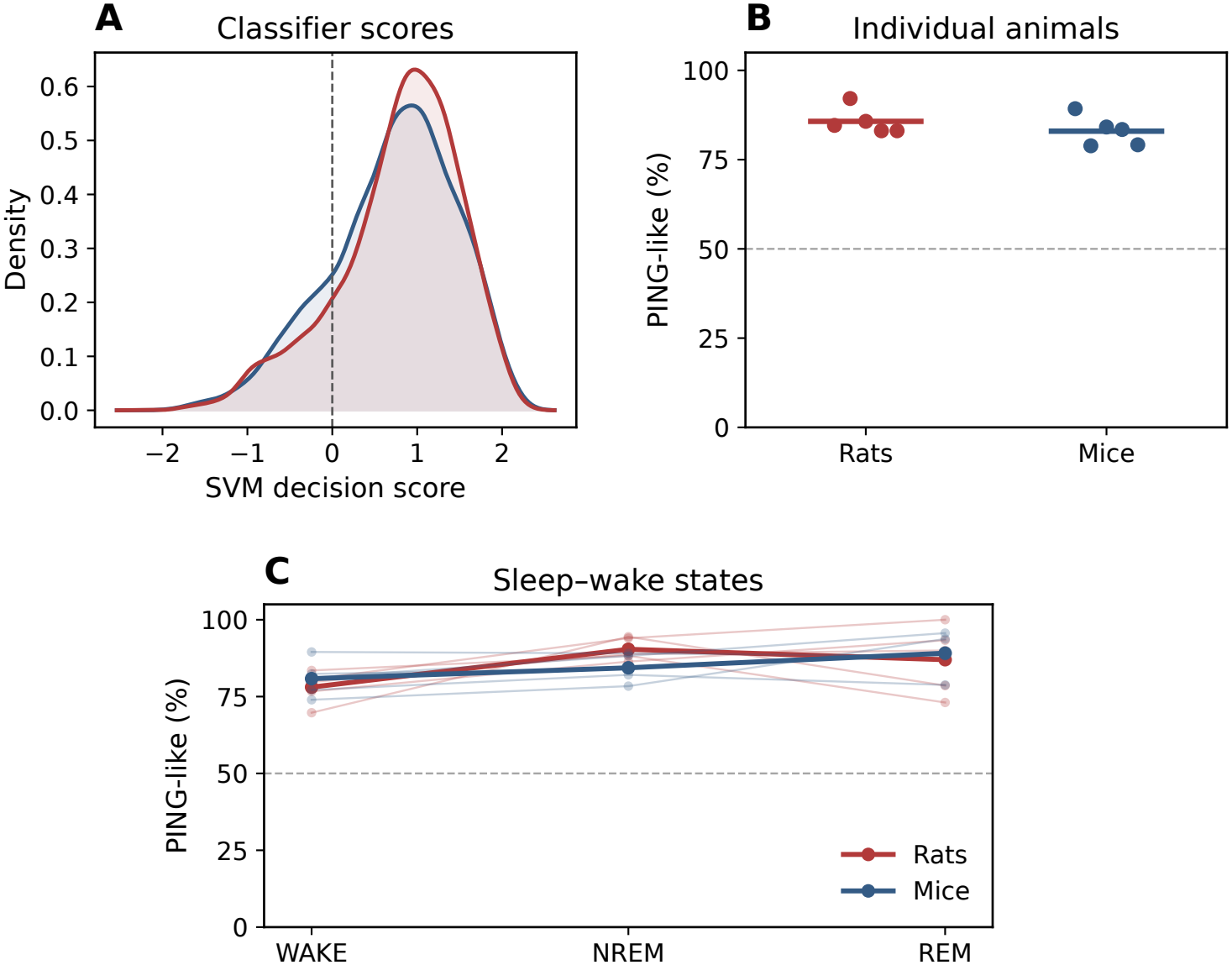
Topological classification of experimental hippocampal gamma bursts. (A) Density of SVM decision scores for rat and mouse gamma bursts. The vertical dashed line separates the ING-like (negative) and PING-like (positive) regions of the decision function. (B) Proportion of PING-like gamma bursts in individual animals, with horizontal solid lines indicating the mean across animals within each species. (C) Proportion of PING-like gamma bursts across sleep and wake states. Thin lines correspond to individual animals, and thick lines indicate the species means. Animals are weighted equally in (B) and (C). Horizontal dashed lines indicate equal proportions of PING-like and ING-like classifications.

As shown in Figure 5B, the proportion of PING-like bursts ranges from approximately 83% to 92% in rats and from 79% to 89% in mice. Giving each animal equal weight yields mean proportions of 85.7% and 83.0%, respectively, indicating that the overall predominance is not driven by a small number of animals.

The distribution of topological signatures also varies across sleep-wake states (Figure 5C). In rats, the mean proportion of PING-like bursts increases from 78.1% during wakefulness to 90.4% during NREM sleep, with all five animals exhibiting this direction of change. The corresponding proportion during REM sleep is 87.0%, although estimates for this state exhibit greater variability across animals. In mice, the mean proportions are 80.8%, 84.4%, and 89.1% during wakefulness, NREM sleep, and REM sleep, respectively. These descriptive comparisons weight animals equally.

The presence of both signatures is consistent with the diversity of gamma generating dynamics described in the hippocampus. Experimental studies provide evidence for oscillations supported predominantly by interneuron networks as well as those arising from recurrent interactions between pyramidal cells and interneurons [38, 39]. The rank function representation offers a complementary perspective on this diversity by characterizing the temporal organization of individual gamma episodes relative to mechanistically defined reference systems.

## 6. Conclusion

This study demonstrates that persistent homology rank functions provide an effective representation for distinguishing mechanistically distinct gamma dynamics. When PING and ING signals are closely matched in amplitude and dominant gamma frequency, the rank functions of their reconstructed trajectories remain strongly distinguishable. The distinction is reproducible across grouped resampling, lies well outside the pair-preserving permutation null distribution, and generalizes to newly generated stochastic realizations. The population rank functions reveal that PING and ING differ not simply in the amount of persistent homological structure, but in its organization across filtration scales. This scale-dependent organization provides an interpretable link between the geometry of reconstructed trajectories and the temporal structure of the underlying oscillations. The robustness experiments further demonstrate that the representation remains informative under reduced sampling rates, moderate measurement noise, and changes in simulation conditions. Its discriminatory ability over relatively short observation intervals supports the extension of the framework to transient oscillatory activity in experimental recordings.

The simulation reference mechanisms represent particular realizations of PING and ING dynamics, whereas experimental local field potentials reflect activity from interacting neuronal populations. Moreover, differences between the construction of simulated signals and the generation of experimentally recorded extracellular signals may affect the transfer of the learned topological distinction to experimental data. Although matching amplitude and dominant frequency controls for differences in these characteristics between the simulated mechanisms, the topological representation may remain sensitive to frequency. Since the mechanisms generating individual experimental gamma bursts are not independently known, the experimental classifications indicate topological correspondence with the reference simulations rather than definitive identification of the underlying physiological mechanisms. The difficulty of establishing these mechanisms in experimental recordings motivates the development of such mathematical approaches while also limiting their validation.

Application of the methodology to in vivo electrophysiological recordings reveals a clear and consistent predominance of PING-like signatures across animals, species and sleep-wake states. This may be suggestive of a biological predominance of PING mechanisms in the hippocampus. Furthermore, we observe no clear bimodality along the SVM decision axis, either in the pooled distributions or within individual animals, suggesting a continuum of topological signatures rather than two clearly separated populations of gamma bursts. This continuum exhibits a clear tendency towards the signatures generated by PING models.

Future investigations incorporating broader families of mechanistic models and experimentally constrained circuit dynamics may further clarify the relationship between topological signatures and their physiological origins. Experimental recordings in which the generating mechanisms are independently constrained would be particularly valuable for assessing the physiological specificity of the learned topological signatures.

Overall, persistent homology rank functions and machine learning offer an interpretable bridge between oscillatory time series, reconstructed state space geometry, and mechanistic characterization. The distinction between PING and ING in a mechanistically controlled setting provides a proof of concept for the use of topological representations in investigating the relationship between observed neural dynamics and their underlying physiological mechanisms.

## Animal methods and ethics

The mouse and rat experiments were approved by the Institutional Animal Care and Use Committee (IACUC) at the University of Michigan Medical School (protocol numbers 00009818 and 00011423). All procedures involving rats were conducted in accordance with the guidelines of the IACUC of the University of Michigan.

Mice and rats were anesthetized with isoflurane, and local anesthesia of the scalp was achieved using bupivacaine. A craniotomy was performed for silicon probe insertion. Probes were inserted using a stereotaxic apparatus in rats and a Sensapex manipulator in mice, following previously described procedures [40, 31].

In rats, hippocampal probes were implanted at stereotaxic coordinates of +0.1 mm anteroposterior, +2.0 mm lateral, and *−*1.6 mm depth relative to bregma. The probes were advanced daily until dense unit activity was observed. In mice, implantation sites were determined using imaging of responses to whisker stimulation. Recordings were performed using Intan headstages and amplifiers while the animals freely behaved or slept in their home cages.

## Data availability

The mouse recordings analyzed in this study are publicly available through the data repository associated with [30]. The rat recordings are available from the authors upon reasonable request.

## Funding and acknowledgments

Samuel W. Akingbade was supported by the Eric and Wendy Schmidt AI in Science Postdoctoral Fellowship, a program of Schmidt Sciences. Brendon O. Watson was supported by the Pritzker Neuropsychiatric Research Consortium, the Michigan Neuroscience Fellowship and NIH R01 MH126137.

## Authors’ contributions

**Samuel W. Akingbade:** Conceptualization, Methodology, Software, Validation, Formal analysis, Investigation, Data curation, Writing – original draft, Writing – review & editing, Visualization, Project administration.

**Lezio S. Bueno-Junior:** Investigation, Resources, Data curation, Writing – review & editing.

**Jeremiah Hartner:** Investigation, Resources, Data curation, Writing – review & editing.

**Brendon O. Watson:** Conceptualization, Methodology, Supervision, Resources, Writing – review & editing.

**Daniel B. Forger:** Conceptualization, Methodology, Supervision, Writing – review & editing.

## Supplementary Material

## S1. Mathematical details of the persistent homology rank function framework

In this section, we provide the detailed mathematical formulation of the persistent homology rank function framework described in Section 3 of the main manuscript.

### S1.1. Persistent homology. Let

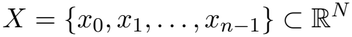

be a finite point cloud embedded in Euclidean space. To associate a topological space to *X*, we consider the Vietoris–Rips construction. For a fixed resolution parameter *t >* 0, the *Vietoris–Rips simplicial complex R*(*X, t*) is defined by including a *k*-simplex with vertices 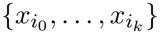 whenever

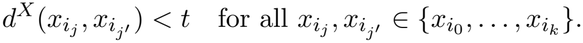

Intuitively, simplices are added whenever their vertices become indistinguishable at resolution *t*. As *t* increases, these complexes form a nested sequence

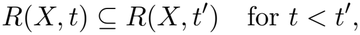

which constitutes a *filtration* of simplicial complexes.

At each resolution level, we compute the simplicial *homology groups*

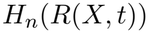

with coefficients in a fixed field, here taken to be ℤ_2_. The generators of these groups correspond to *n*-dimensional topological features: connected components for *n* = 0, loops for *n* = 1, voids for *n* = 2, and so forth. In this work we restrict attention to one-dimensional homology, *n* = 1.

A filtration of simplicial complexes induces a corresponding sequence of homology groups,

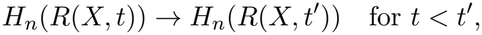

via canonical homomorphisms induced by the inclusions in the filtration. The resulting collection is called a *persistence module*. Persistence modules arising from these finite filtrations admit a unique decomposition into a direct sum of interval modules, up to permutation [5]. The multiset of intervals in this decomposition is called the *barcode*, and each interval represents the lifespan of a topological feature.

The information on the *n*-dimensional homology generators across all resolution levels can be encoded in a *persistence diagram P*_*n*_. The diagram consists of:

- for each persistent *n*-dimensional homology class indexed by *l*, a point

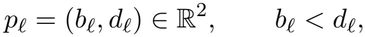

where *b*_*ℓ*_ and *d*_*ℓ*_ denote, respectively, the birth and death values of the class. If several classes have the same birth and death values, the corresponding point is assigned the appropriate multiplicity *µ*_*ℓ*_;

- by convention, all points on the diagonal

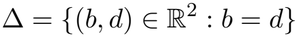

are included with infinite multiplicity.

The horizontal and vertical axes of a persistence diagram represent birth and death values, respectively.

### S1.2. Persistent homology rank function

Persistence diagrams provide a compact description of the birth and death of topological features, but their variable cardinality and unordered structure make them inconvenient for direct use with many standard machine learning methods. We therefore represent the one-dimensional homology information using the *persistent homology rank function*. In the one-parameter setting considered here, the rank function is mathematically equivalent to the persistence barcode or persistence diagram and therefore retains the full birth and death information rather than serving only as a summary statistic [22]. Its functional representation can subsequently be evaluated on a common finite grid to obtain fixed-dimensional features for classification.

#### S1.2.1. Rank invariant of a one-parameter persistence module

Let *M* = *{M*_*t*_*}*_*t∈*ℝ_ denote a pointwise finite-dimensional one-parameter persistence module associated with the Vietoris–Rips filtration of a delay-coordinate point cloud. For filtration parameters *s ≤ t*, let

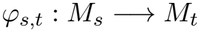

denote the structure map of the persistence module. The rank invariant is defined by

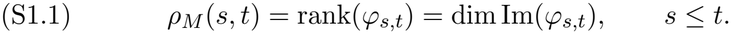

Thus the quantity *ρ*_*M*_ (*s, t*) records the number of independent homology classes present at filtration scale *s* that persist to the later scale *t*. Using the barcode decomposition, the same quantity can be written as

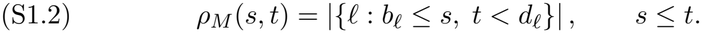

Thus each interval contributes to every ordered pair of filtration values for which the class has already appeared but has not yet disappeared. Longer-lived intervals influence a larger region of the (*s, t*) domain, while intervals occupying different filtration scales contribute to different regions even if their persistence lengths are identical.

The same relation can be viewed geometrically in the persistence diagram plane. If

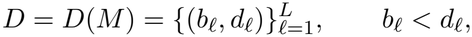

is the corresponding persistence diagram, then for every *s ≤ t*,

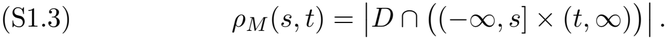

In other words, a rank value is a cumulative count of persistence diagram points lying to the left of the birth threshold *s* and above the survival threshold *t*. This cumulative formulation preserves the joint arrangement of birth and death scales rather than reducing each interval to its lifetime alone. Consequently, persistence diagrams with similar total persistence can still produce distinct rank functions when the locations and overlap patterns of their intervals differ.

The rank function may therefore be viewed as a functional reorganization of the barcode. It does not introduce new topological information; rather, it expresses the same one-parameter persistence structure in a form that is amenable to comparison across observations. For finite barcodes, changes in the rank surface encode the interval endpoints, which explains why the complete rank invariant determines the barcode. This property distinguishes the rank function from scalar summaries that retain only aggregate quantities such as the number or total lifetime of persistent features.

For use with the classifier considered here, we represent *ρ*_*M*_ on a finite common grid. Let

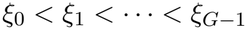

be *G* ordered grid locations spanning a common filtration interval. The interval is chosen to encompass the relevant finite birth and death scales of the reference persistence diagrams. Within each classification analysis, a common filtration range ensures that corresponding grid locations describe the same regions of filtration scale across observations.

Each persistence interval [*b*_*l*_, *d*_*l*_) is then mapped to corresponding birth and death grid indices *p*_*l*_ and *q*_*l*_.

The discretized rank representation associated with a persistence diagram

*D* is defined by

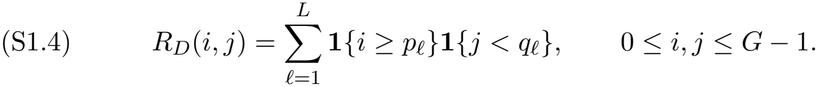

For ordered grid locations *i ≤ j, R*_*D*_(*i, j*) counts the persistence intervals that have been born by the first filtration scale and remain alive at the second, and is therefore a direct discretization of the rank function. For computational use, we retain the same cumulative counting rule over the full *G × G* grid; entries with *i > j* form a deterministic extension of the representation rather than additional values of the canonical rank invariant. Each persistence interval contributes to a rectangular region of the grid, and the final matrix is obtained by superposing these contributions. Consequently, the representation reflects both the filtration scales at which persistent features appear and disappear and the overlap of their lifetimes.

In the analysis, *G* = 20, yielding a 20 *×* 20 matrix. This matrix is vectorized according to a fixed convention,

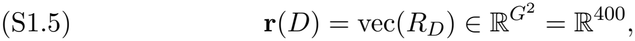

so that every observation is represented in the same 400-dimensional feature space regardless of the number of points in its persistence diagram.

### S1.3. Delay coordinate reconstruction

A scalar time series provides only a one-dimensional observation of a dynamical system whose state may evolve in a higher-dimensional phase space. Delay coordinate reconstruction provides a means of recovering the geometry of this underlying state space from successive observations of a single measured quantity. The theoretical basis for this construction is Takens’ embedding theorem [26].

Let *S* be a compact smooth manifold of dimension *r* representing the state space of a dynamical system, let Φ^*t*^ : *S → S* denote its evolution, and let

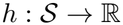

be a smooth scalar observation function. For a fixed delay *δ >* 0, consider the delay coordinate map

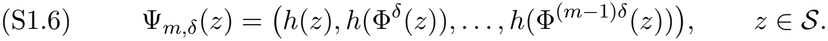

Takens’ theorem states that, under generic smoothness conditions on the dynamics and observation function, a delay map with *m* = 2*r*+1 coordinates defines an embedding of the underlying state manifold into ℝ^2*r*+1^ [26]. Thus, although the original system is observed through only the scalar function *h*, the delay coordinate representation can preserve the state-space structure up to a smooth change of coordinates.

For experimentally observed time series, the full state *z ∈ S* is not accessible. Instead, one observes a finite trajectory sampled at discrete times. If

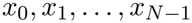

denotes such a uniformly sampled scalar signal, the continuous delay map in Eq. (S1.6) leads to the finite delay-map construction

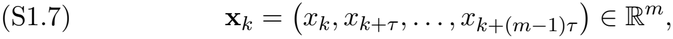

where *m* is the embedding dimension and *τ* is the delay expressed in samples.

The admissible indices satisfy

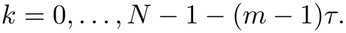

Consequently, the temporal ordering of a one-dimensional signal is transformed into a geometric trajectory in an *m*-dimensional reconstruction space. Periodic or recurrent temporal behavior is thereby represented geometrically through recurrent structure in the reconstructed trajectory. For further examples of the application of persistent homology to time series through delay coordinate reconstruction, see [27, 28].

Takens’ theorem provides the theoretical motivation for delay coordinate reconstruction, but it does not by itself prescribe the embedding parameters for a finite, noisy sampled signal. For the primary simulation analysis, the gamma-band filtered LFP is reconstructed using

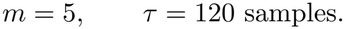

At the common sampling frequency of 10 kHz, this corresponds to a temporal delay of 12 ms.

## S2. Supplementary figures and tables

**Figure S1.**
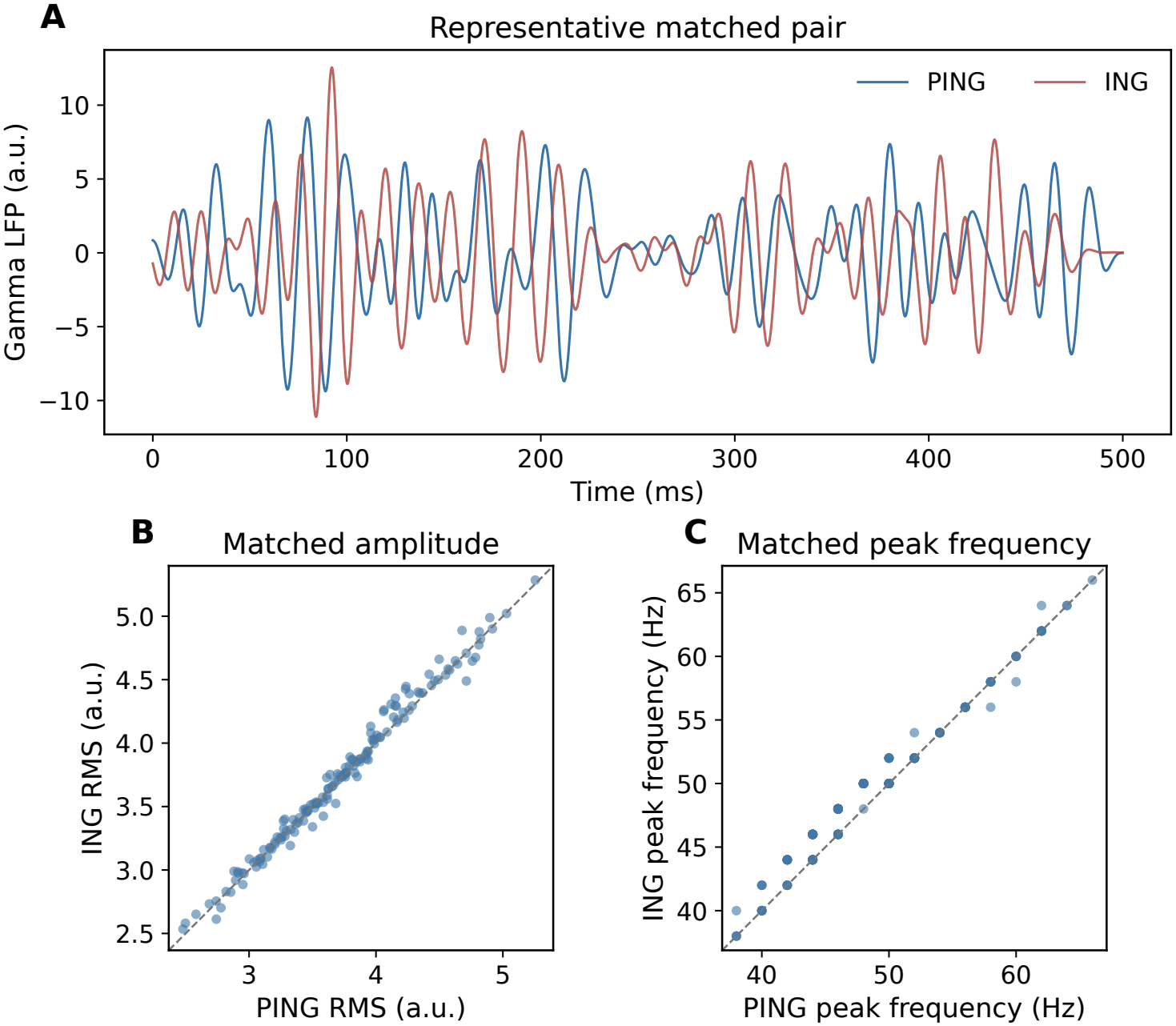
PING and ING simulation cohort matched for amplitude and frequency. (A) Representative gamma-filtered LFPs from one matched PING and ING pair. (B) Centered RMS for all 154 matched pairs. (C) Dominant gamma frequency for the same pairs. The dashed diagonals in (B) and (C) indicate equality between PING and ING values.

**Table S1.** Principal features of the PING and ING reference networks. Parameter values are taken from [23].

| Parameter | PING | ING |
|---|---|---|
| Network populations | RS + FS | RS + FS + FS2 |
| Population sizes | 20,000 RS; 5,000 FS | 20,000 RS; 4,000 FS; 1,000 FS2 |
| *τ<sub>e</sub>* | 1.5 ms | 5 ms |
| *τ<sub>i</sub>* | 7.5 ms | 5 ms |
| RS/FS connection probability | 0.02 | 0.02 |
| FS2-specific connectivity | not applicable | 0.03 to 0.60 |
| Synaptic delay | 1.5 ms | 1.5 ms |

**Figure S2.**
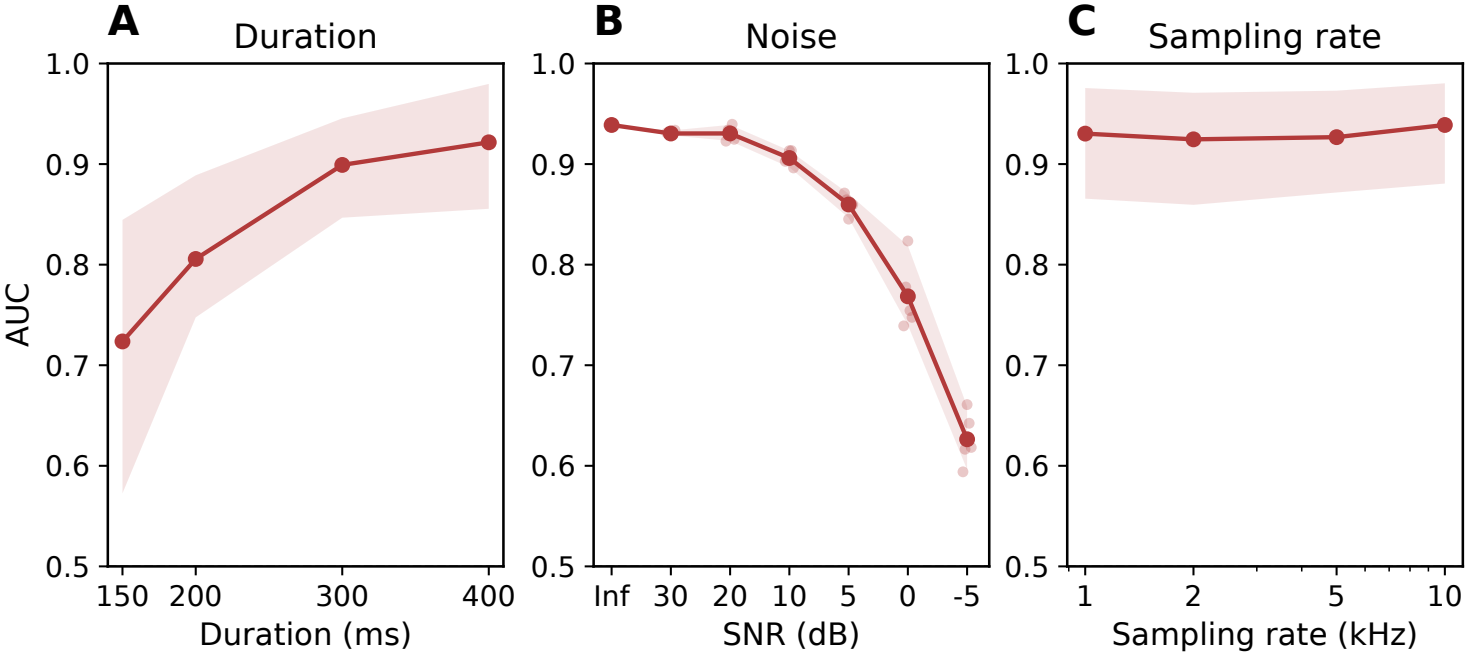
Robustness of rank function classification of PING and ING gamma oscillations. (A) Observation duration, (B) signal-to-noise ratio, and (C) sampling rate. Points indicate mean AUC, and shaded regions span the 2.5th and 97.5th percentiles across held-out cross-validation scores in (A) and (C), and across noise realization means in (B).

**Figure S3.**
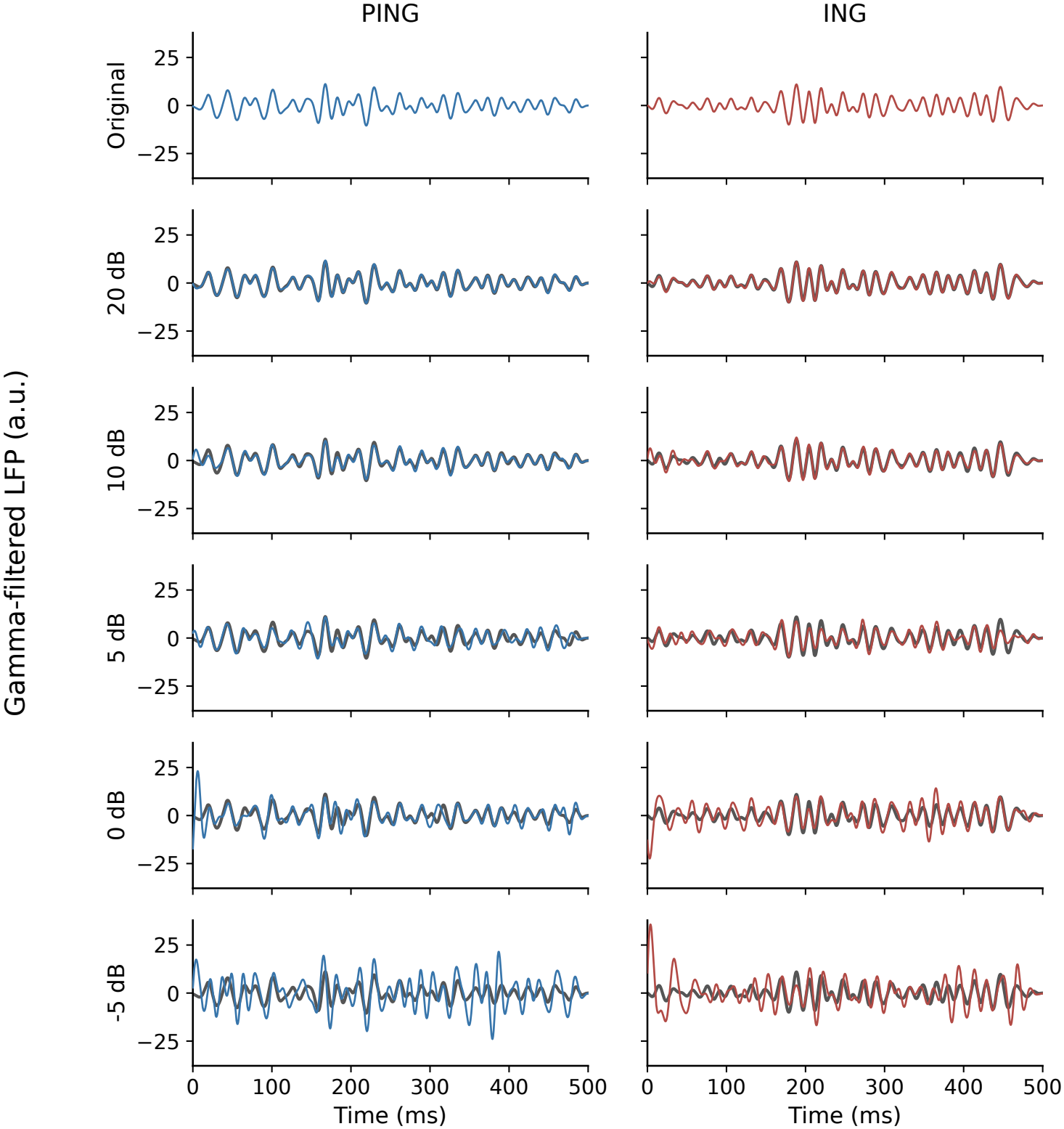
Simulated PING and ING waveforms at different noise levels. One PING trace (left) and one ING trace (right) are shown following the addition of band-limited Gaussian noise (30–80 Hz) at the indicated SNR levels, with the corresponding original waveforms overlaid in gray. The top row shows the original gamma-filtered LFP signals. All panels share identical time and amplitude scales.

**Figure S4.**
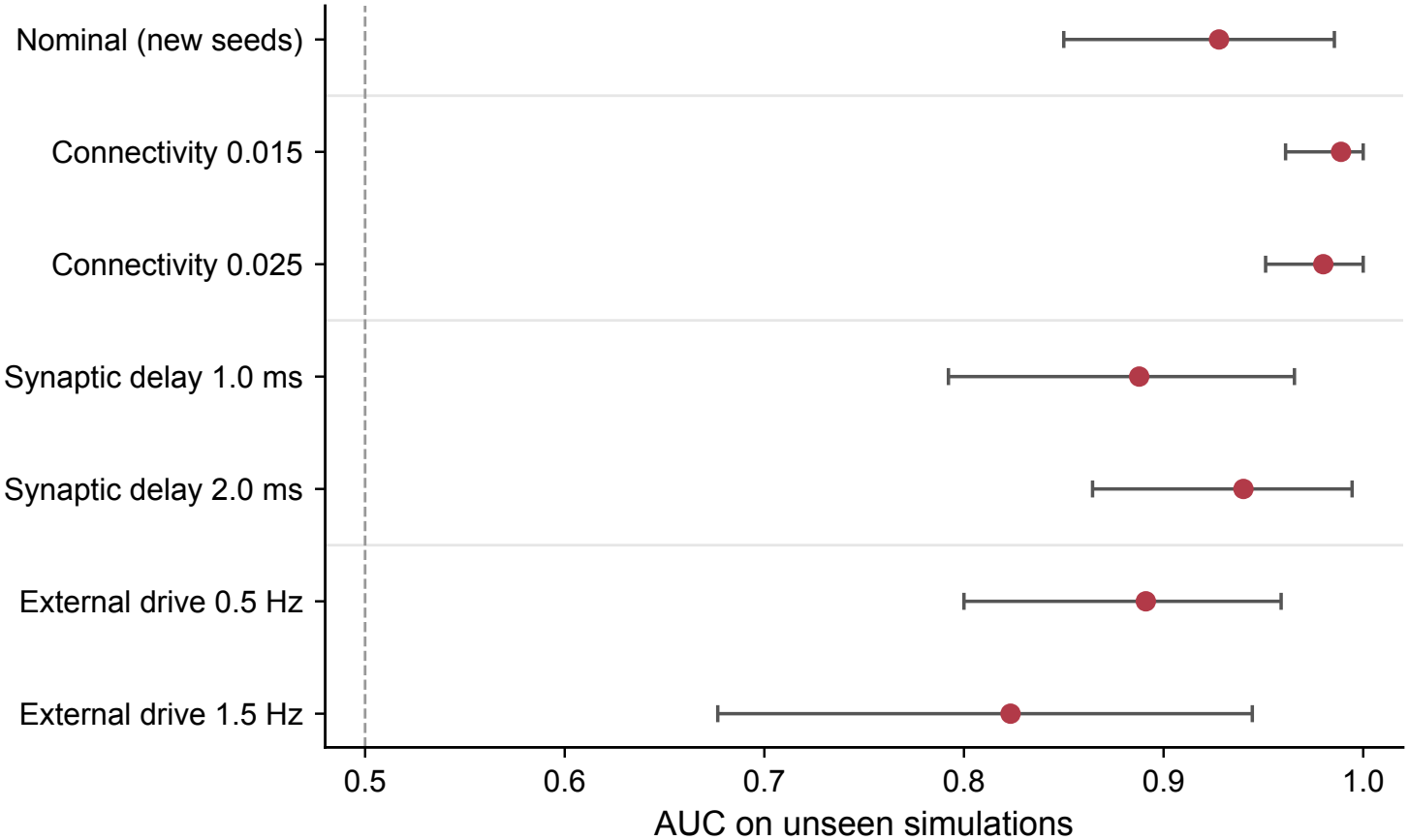
Generalization of rank function classification across unseen simulation conditions. AUC for PING and ING discrimination in independently generated simulation seeds and under perturbations of shared connectivity, synaptic delay, and external-drive modulation. Points indicate AUC values, and horizontal bars represent 95% paired-seed bootstrap percentile confidence intervals.

**Figure S5.**
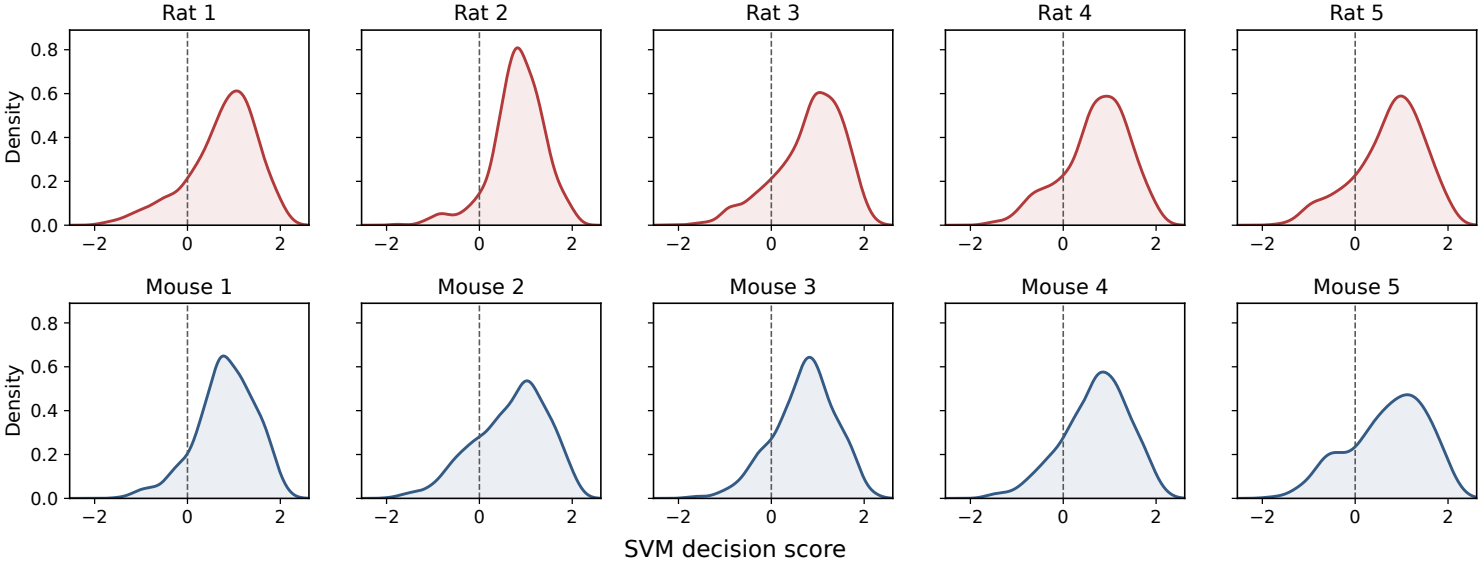
Distribution of classifier decision scores for individual animals. Kernel density estimates of classifier scores for hippocampal gamma bursts recorded from five grass rats (top) and five mice (bottom). The vertical dashed line at zero indicates the decision boundary, with positive and negative scores corresponding to PING-like and ING-like classifications, respectively.

